# Dynamics of Osmotic Response in *Caenorhabditis elegans* Using an Integrated Automated Fluidic and Imaging Platform

**DOI:** 10.64898/2026.12.05.771627

**Authors:** Parsa Safaeian, Zeenat Habib, Madysen Acosta, Salman Sohrabi

## Abstract

Organisms must adapt to environmental changes to maintain physiological function. Hyperosmotic stress causes *Caenorhabditis elegans* to rapidly lose water and shrink within minutes, followed by gradual recovery over hours and acclimation over days. However, how the initial loss of hydrostatic pressure influences the response of animal to subsequent changes in osmolarity remains unclear. We developed a high-throughput six-well platform integrating a programmable fluidic device, time-lapse imaging, and automated segmentation to measure body length and volume in individual, freely moving worms. By preserving individual identity throughout successive treatments, the platform enables continuous tracking of morphological responses to environmental conditions. Using this system, we characterized responses to different osmolytes, stepwise increases in osmolarity, and recovery following hyperosmotic shock. We further investigated the dynamics of osmotic recovery by exposing animals to deionized water at different stages of recovery and examining the effects of pharmacological treatments that alter muscle contraction and relaxation. Our findings suggest that pharyngeal pumping plays an important role in maintaining internal hydrostatic pressure and regulating the uptake of water and dissolved compounds. Mouth closure following hyperosmotic shock may limit water uptake, and reduced pharyngeal pumping may restrict drug uptake. Drug responses were also delayed in dilute medium, a condition associated with elevated pumping activity, suggesting that uptake depends not only on whether the mouth is open but also on the dynamics of pharyngeal pumping. These findings support a model in which mouth closure and modulation of pharyngeal pumping serve as a first line of defense against osmotic stress and regulate exposure to dissolved chemicals in the surrounding environment.

## Introduction

In *Caenorhabditis elegans*, internal hydrostatic pressure holds the elastic cuticle under tension [1]. When the surrounding medium becomes hyperosmotic, water leaves the animal, reducing internal pressure and cuticle tension as the body shrinks within minutes [2]. Even if the medium remains hyperosmotic, worms can regain much of their lost volume over the next several hours [2, 3]. An animal’s dimensions at a given osmolarity therefore depend on when they are measured relative to the onset of exposure.

The kinases WNK-1 and GCK-3 contribute to acute volume recovery, with GCK-3 acting in the hypodermis and intestine [3]. In mammalian cells, WNK1 responds to molecular crowding during cell shrinkage [4]. During sustained exposure, glycerol synthesis involving *gpdh-1* and *gpdh-2* helps the animal retain water and tolerate hyperosmotic conditions [2, 5]. Lamitina et al. found that whole-animal glycerol levels had increased approximately threefold by 3 h of exposure to 200 mM NaCl [2]. In a separate experiment, worms acclimated for one week on 400 mM NaCl agar gained approximately 30% in volume within 5 min of transfer to 21 mM NaCl agar [2]. The rapid swelling of these salt-acclimated animals raises a question about an earlier stage of the response. If baseline osmolarity is restored while a worm is still shrunken, does it regain volume as rapidly as it lost it?

The rate of swelling may also depend on the route by which water enters the animal. The cuticle forms a selective barrier to many dissolved compounds [6], but the relative contributions of water exchange across the body surface and through the digestive tract during an osmotic shift remain unclear [2]. Each pharyngeal pump draws liquid through the mouth, then expels much of it while retaining food particles [7]. Pumping slows after food removal [8], and even in food-free buffer, wild-type worms pump more frequently at lower osmolarity. The mechanosensitive channel PEZO-1 contributes to this response [9]. The pharynx also senses the composition of the ingested fluid. Its I3 neuron detects cations and contributes to salt stress tolerance [10]. These observations prompted us to ask whether ionic and nonionic solutes produce similar deformation at matched osmolarity and whether treatments that alter pharyngeal activity change how rapidly worms shrink or swell.

These questions matter when using osmotic deformation to estimate internal pressure and study cuticle mechanics [1]. Body length alone is difficult to interpret because both water loss and contraction of the body-wall muscles can shorten a worm [1, 11, 12]. Measuring centerline length and projected area in the same image allows body volume to be estimated geometrically [13]. Following length and volume together then reveals whether shortening is accompanied by volume loss and whether the two measurements return to baseline at the same rate. Microfluidic and multiwell platforms enable longitudinal imaging of individual worms [14, 15, 16, 17]. Image analysis has been used to estimate age and lifespan [18] and to track freely moving worms at high magnification [19].

Here, we developed a six-well platform that combines programmable fluid exchange, repeated imaging, and automated image segmentation. Each treatment well contains 79 miniwells that share a common medium, so a single solution exchange exposes the entire cohort. Each worm moves freely within its own miniwell, allowing us to track its body length and volume relative to its own baseline. We compared acute responses to NaCl, sorbitol, and glycerol at matched osmolarity. We then measured shrinkage during stepwise increases in NaCl osmolarity and recovery during sustained hyperosmotic exposure. We also examined how worms responded when we restored baseline osmolarity or replaced the medium with deionized water. Using levamisole and 2,3-butanedione monoxime (BDM), we tested whether altering neuromuscular activity changed how rapidly worms shrank or swelled. These experiments showed how the duration and sequence of osmotic exposures shape the timing and extent of shrinkage and recovery in *C. elegans*.

## Results

To determine how the body size of *C. elegans* changes over a treatment sequence, we need to follow the same worms over time and relate each measurement to the onset of exposure. In conventional 96- or 384-well plates, researchers prepare solutions at the required concentrations and exchange the medium one well at a time. Each additional treatment step repeats this process across the plate. Because wells receive each solution in succession, even animals on the same treatment schedule may have been exposed for different lengths of time when imaged.

The workload grows further during image analysis. At each time point, manual analysis requires tracing the worm’s outline to measure projected area and its centerline to measure body length. Each additional time point therefore requires two new measurements per animal, and differences in numerous measurements introduce variability [20]. We developed a platform that synchronizes medium changes across animals, tracks each worm throughout the treatment sequence, and uses computer vision to fully automate measurements of projected area and body length.

### Integrated automated fluidic and imaging platform

We modified a standard six-well culture plate to accommodate 79 miniwells per treatment well, providing space for 474 individually housed animals (Figure 1a). The lid incorporates fluid delivery and suction connections above each treatment well (Figure 1a). All 79 animals in a treatment well share the same medium, so a single solution change reaches the entire cohort (Figure 1b). As animals move freely within their miniwells, brightfield or fluorescence images can be acquired at 10× magnification with exposure times as short as 2 ms to minimize motion blur. Our platform also records each worm’s identity and acquisition time for every image and the timing of medium changes in each treatment well.

**Figure 1.**
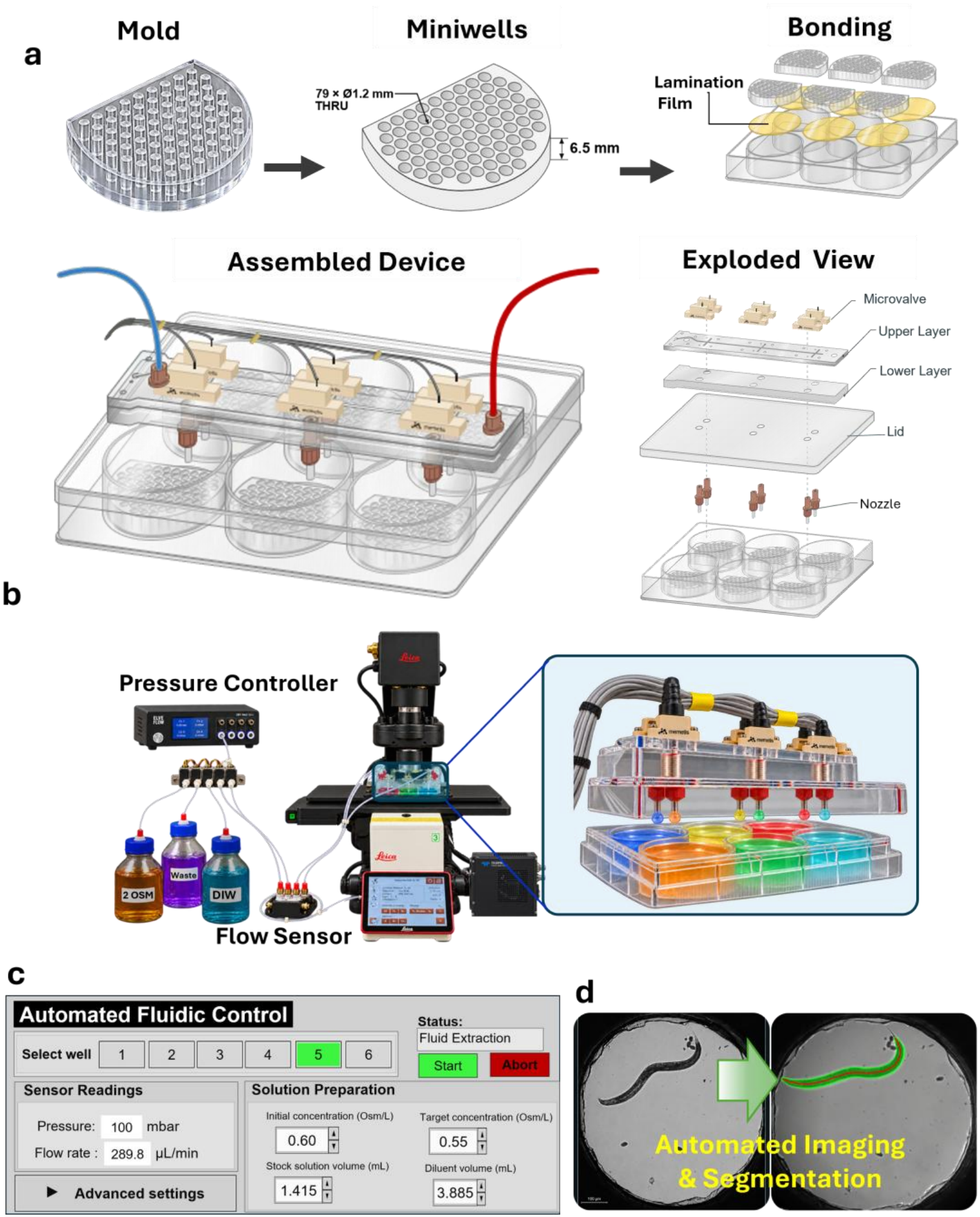
Integrated automated fluidic, imaging, and image analysis platform. **(a)** Polydimethylsiloxane (PDMS) miniwell arrays are cast from a master mold and bonded to flat poly(methyl methacrylate) (PMMA) substrates with a silicone adhesive film. Each well of a standard six-well plate holds one 79-miniwell array, accommodating 474 individually housed *C. elegans* per plate. Two PMMA layers on the modified lid house the fluid channels and support the microvalves. In the assembled device, the red tube is used for suction, and the blue tube delivers solution. **(b)** The enlarged view shows the modified lid and miniwell arrays. Microvalves control medium exchange in selected treatment wells. Delivery lines supply deionized water (DIW, Solution 1) and 2 Osm/L NaCl stock (Solution 2), and suction lines carry withdrawn medium to waste. **(c)** The LabVIEW interface displays the selected well, current and target osmolarities, and calculated delivery volumes. Advanced settings allow users to adjust fluid handling parameters and view the volume dispensed from each reservoir. **(d)** A representative brightfield image shows the body mask generated by deep learning segmentation and the centerline extracted by skeletonization. The mask defines projected body area (*A*), and the centerline gives body length (*L*). The following conventions apply to the experimental plots in this study. Osmolarity values shown in the figure labels (Osm) are in Osm/L. Vertical dashed lines indicate solution changes, and horizontal blue lines mark baseline values. Sample sizes indicate individual worms.

For the osmotic stress experiments described here, one reservoir contains deionized water (DIW, Solution 1), and the other contains a 2 Osm/L NaCl stock solution (Solution 2). Users enter the current and target osmolarities for a treatment well through a custom LabVIEW interface. The program uses these values to calculate the required volumes of DIW and NaCl stock solution. Once users select the treatment well, the automated medium change begins (Figure 1c), and they can monitor its progress through the interface. The program first withdraws the existing medium into a waste container and clears the tubing. It then dispenses the calculated volume of DIW, clears the tubing again, and dispenses the calculated volume of NaCl stock solution. A final tubing flush completes the cycle. From well selection through the final flush, the entire process takes no more than 2 min and requires no further manual intervention. Users can also customize treatment conditions by changing the reservoir solutions and adjusting the number of treatments, the time between treatments, and the imaging schedule.

### Automated imaging and analysis

Imaging is performed using an inverted microscope. Each miniwell is assigned a unique identifier, and its position is mapped for automated brightfield imaging at user-defined intervals. To keep each animal’s full body in frame as it moves freely, we use a 10× objective with a field of view of approximately 1.25 × 1.25 mm. At an image resolution of 2400 × 2400 pixels, this corresponds to 0.52 µm per pixel. Exposure times as short as 2 ms minimize motion blur during thrashing. When the animal raises or lowers its head, however, the head can appear shortened in a two-dimensional image even if it remains in focus. To capture a frame in which the entire body outline is clearly visible, images are acquired at multiple z-positions near the focal plane.

A Python pipeline uses a deep learning segmentation model to generate a body mask within the selected bounding box (Figure 1d). The mask provides the projected body area, *A*, and skeletonization yields the centerline used to measure body length, *L*. Volume is estimated from these measurements using a geometric approximation [13]. Mask and centerline overlays on the original images are reviewed to identify and exclude erroneous measurements. The remaining measurements are organized by animal identity, acquisition time, and treatment conditions. Changes in body length and volume are calculated relative to each animal’s baseline. The pipeline generates spreadsheets containing all labeled measurements and separately exports the corresponding images with segmentation masks and centerline overlays for review and verification.

### Hyperosmotic shock induces rapid shrinkage followed by gradual recovery

We asked whether external osmolarity alone determines the extent of acute shrinkage in *C. elegans* or whether the identity of the solute also matters. For each animal, we measured body length and volume in M9 buffer (approximately 0.35 Osm/L) and again after replacing the buffer with a 0.8 Osm/L solution of NaCl, sorbitol, or glycerol. NaCl dissociates into Na^+^ and Cl^−^ and contributes to ionic strength, whereas sorbitol and glycerol are uncharged polyols. Sorbitol has six carbons and exhibits low permeability during acute exposure [21]. Glycerol has three carbons and can cross cell membranes through aquaglyceroporins [22]. *C. elegans* also synthesizes and accumulates glycerol during osmotic acclimation [2, 5]. Within 1–3 minutes of solution exchange, all three treatments produced comparable reductions from baseline in both body length and volume (Figure 2a, b). Across solutes, the decrease in volume accompanying body shortening was consistent with water loss driven by the increase in external osmolarity [2, 3]. Such water loss lowers the internal hydrostatic pressure that helps maintain body shape [1].

**Figure 2.**
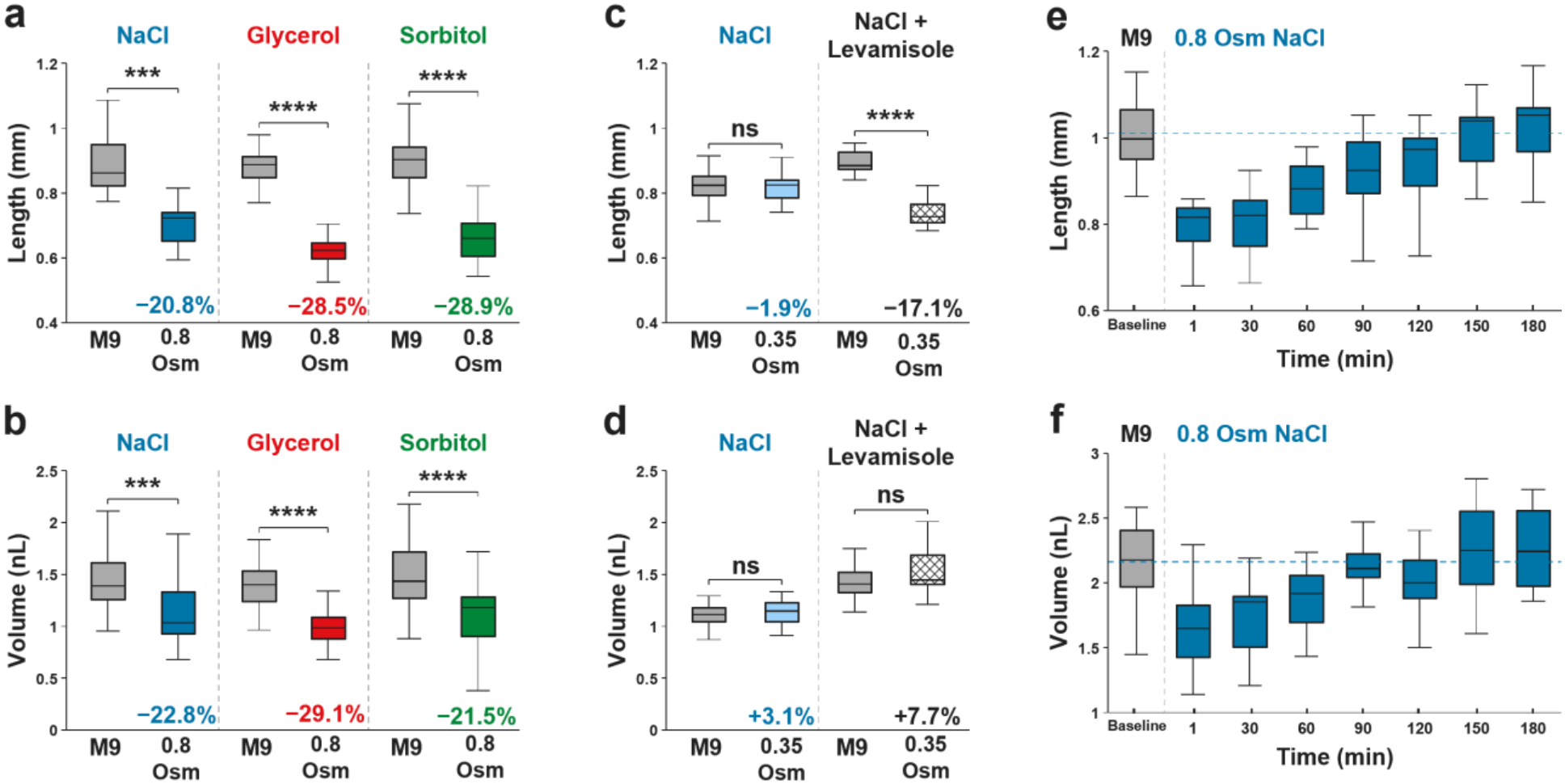
Rapid shrinkage across different osmolytes and gradual recovery during sustained exposure. **(a, b)** Body length (a, mm) and volume (b, nL) following exposure to 0.8 Osm/L NaCl, glycerol, or sorbitol (*n* = 23, 28, and 32, respectively). **(c, d)** Body length (c) and volume (d) after M9 buffer was exchanged for 0.35 Osm/L NaCl alone (*n* = 48) or 0.35 Osm/L NaCl containing 5 mM levamisole (*n* = 18). **(e, f)** Body length (e) and volume (f) during 3 h (180 min) of continued exposure to 0.8 Osm/L NaCl (*n* = 14). Boxes show the interquartile range, central lines indicate medians, and whiskers extend to the most extreme observations within 1.5 times the interquartile range from the box limits. Individual data points and outlier symbols are not displayed. Animals were maintained in M9 for 1 h before treatment and imaged at four time points during this period. Measurements from these sessions were averaged for each animal to establish its baseline. Percentage annotations show the mean across animals of the percentage change from each animal’s baseline. Comparisons involving selected low exposure values are exploratory. Statistical comparisons in panels a–d used two-sided exact Wilcoxon signed-rank tests on matched animals. Holm correction was applied separately to the six comparisons across panels a and b and the four comparisons across panels c and d. Symbols indicate adjusted *P* values (***, *P* ≤ 0.001, ****, *P* ≤ 0.0001, and ns, *P* > 0.05). Osmolarity values shown in the figure labels (Osm) are in Osm/L. Vertical dashed lines indicate solution changes, and horizontal blue lines mark baseline values. Sample sizes indicate individual worms.

To test whether ionic composition affected body dimensions, we changed M9 buffer to 0.35 Osm/L NaCl while maintaining the same nominal osmolarity. M9 contained NaCl, phosphate salts, and MgSO_4_, whereas NaCl was the only salt in the new medium. Neither body length nor volume changed significantly from the M9 baseline (Figure 2c, d; Supplementary Figure S1a, b). These results identify external osmolarity as the primary driver of acute shrinkage, across the solutes and ionic conditions tested. To distinguish body shortening caused by muscle contraction from shortening associated with osmotic water loss, we treated animals with levamisole at baseline osmolarity and measured both body length and volume. Levamisole activates nicotinic acetylcholine receptors, inducing sustained muscle hypercontraction and body shortening [23, 24]. At the concentration used (5 mM), levamisole contributed only a small amount to the solution osmolarity (0.01 Osm/L), allowing muscle hypercontraction to be examined without inducing an osmotic shock. Levamisole significantly shortened the body but produced no significant volume change (Figure 2c, d).

Worms shrank rapidly after hyperosmotic shock, becoming shorter and losing volume within 2 minutes. During continued exposure to 0.8 Osm/L NaCl, both metrics gradually recovered toward baseline, suggesting that the worms were regaining their original internal pressure (Figure 2e, f; Supplementary Figure S1c, d). Body length and volume also recovered toward baseline during sustained exposure to 0.8 Osm/L sorbitol or glycerol (Supplementary Figure S1e–h). Previous studies also reported volume recovery during continued hyperosmotic exposure, with partial recovery at 400 mM NaCl [21] and complete recovery within 2–3 h in a representative animal at 365 mM NaCl [25]. One molecular response that may contribute to longer-term acclimation is increased glycerol synthesis. Hyperosmotic stress induces expression of gpdh-1, which encodes an enzyme involved in glycerol synthesis [5]. During continued exposure to 200 mM NaCl, whole-animal glycerol levels began to rise at approximately 3 h and peaked by 24 h [2].

### Body length and volume decline approximately linearly during stepwise hyperosmotic exposure

The shrinkage observed after hyperosmotic stress prompted us to ask how the degree of loss of internal pressure varied with external osmolarity. To address this question, we continuously imaged the worms as we increased NaCl osmolarity stepwise from 0.35 Osm/L (M9) to 1 Osm/L. To minimize the effect of recovery, which occurred over hours during continued hyperosmotic exposure (Figure 2e, f), we increased osmolarity every 3 min for 30 min. These short intervals allowed us to measure acute shrinkage at each step while limiting the time available for the worms to acclimate. Body length and volume decreased approximately linearly with increasing osmolarity before approaching a plateau near 0.8 Osm/L (Figure 3a, b; Supplementary Figure S2a, b). This plateau is consistent with a model in which internal pressure approaches zero as water leaves the animal [1].

**Figure 3.**
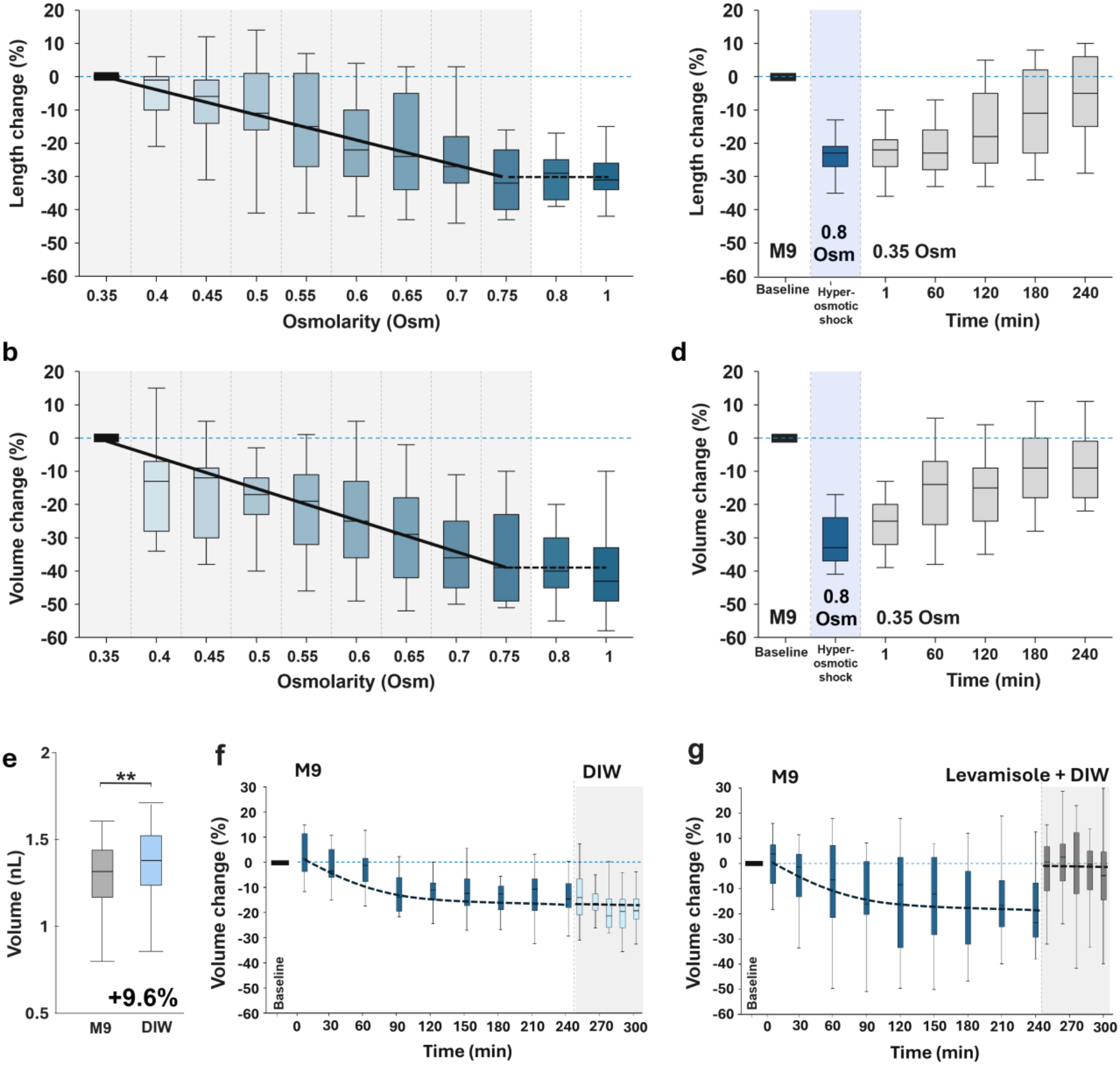
Linear shrinkage during progressive hyperosmotic shock and dependence of the hypoosmotic response on prior exposure. **(a, b)** Percentage changes in body length (a) and volume (b) during a 30-min stepwise increase in environmental osmolarity from 0.35 to 1.0 Osm/L, with solution changes every 3 min (*n* = 20). **(c, d)** Percentage changes in body length (c) and volume (d) after exposure to 0.8 Osm/L NaCl and subsequent transfer to 0.35 Osm/L NaCl, with recovery monitored for 240 min (*n* = 30). **(e)** Body volume in M9 and after direct transfer to deionized water (DIW; *n* = 23). The mean individual percentage increase in volume was 9.6%. **(f, g)** Percentage changes in volume during 240 min of incubation in M9 and the subsequent 60 min after introduction of DIW alone (f) or DIW containing levamisole (g; *n* = 30 per condition). In panel e, ** indicates *P* ≤ 0.01. Osmolarity values shown in the figure labels (Osm) are in Osm/L. Vertical dashed lines indicate solution changes, and horizontal blue lines mark baseline values. Sample sizes indicate individual worms.

### Prior hyperosmotic shock limits immediate swelling under hypoosmotic conditions

We then asked whether restoring the medium to baseline osmolarity would reverse shrinkage as rapidly as it developed. Once baseline osmolarity was restored, length and volume recovered gradually toward their initial values (Figure 3c, d; Supplementary Figure S2c, d), as they did during continued hyperosmotic exposure (Figure 2e, f). To determine whether this occurs specifically after hyperosmotic shock or whenever animals are shifted to hypoosmotic conditions, we changed the solution from M9 to DIW (0 Osm/L) and observed a rapid increase in volume (Figure 3e; Supplementary Figure S2e). Therefore, the animals’ exposure to hyperosmotic shock appears to limit immediate swelling after a hypoosmotic shift.

Hyperosmotic shock reduces pharyngeal pumping in *C. elegans* [26], and the cuticle limits the passage of many dissolved compounds [6]. We therefore asked whether sustained pharyngeal pumping maintains internal pressure by providing the main route for water intake through the mouth. If so, reduced pumping after hyperosmotic shock could explain why the worms failed to swell rapidly when we lowered the external osmolarity. Dallière et al. [8] found that pharyngeal pumping in wild-type *C. elegans* decreased immediately after food removal. Although pumping increased over the next 2 h, the average pumping rate during prolonged food deprivation remained below that of fed animals. We therefore examined whether worms would still swell in DIW after prolonged incubation in food-free M9. Body volume declined during incubation in M9 and continued to decrease after DIW was introduced (Figure 3f). Because levamisole induces body-wall muscle hypercontraction [23, 24], we reasoned that it might force the mouth open and allow water to enter. When we added DIW containing levamisole after the same M9 incubation, body volume increased sharply toward its initial baseline (Figure 3g). Volume also increased when DIW containing levamisole was introduced after 60 min in M9 (Supplementary Figure S2f). This increase is consistent with water entering through the mouth and contributing to the observed swelling.

### Impaired pharyngeal pumping may alter how rapidly worms shrink after hyperosmotic shock

To test this further, we wondered how the rapid response of animals to hyperosmotic shock would be affected if we chemically compromised pharyngeal pumping. During each pump, the pharyngeal muscles contract to open the lumen and draw fluid in through the mouth [7]. We therefore used 2,3-butanedione monoxime (BDM), which inhibits these contractions [27]. Worms were first treated with 150 mM BDM in M9. Volume decreased slightly during pretreatment, possibly because adding BDM increased the calculated osmolarity of the medium from approximately 0.35 to 0.50 Osm/L. With NaCl alone, worms shrank within 2–3 min of hyperosmotic shock (Figure 2f). When the same shock was applied with BDM still present, volume declined more gradually. It reached its minimum approximately 30 min after the onset of shock, remained near that level until about 50 min, and then recovered during continued hyperosmotic exposure (Figure 4a). Volume also declined gradually and then partially recovered during exposure to 0.9 Osm/L NaCl with BDM (Supplementary Figure S3a). The delay in shrinkage may reflect the inhibitory effect of BDM on pharyngeal pumping [27].

**Figure 4.**
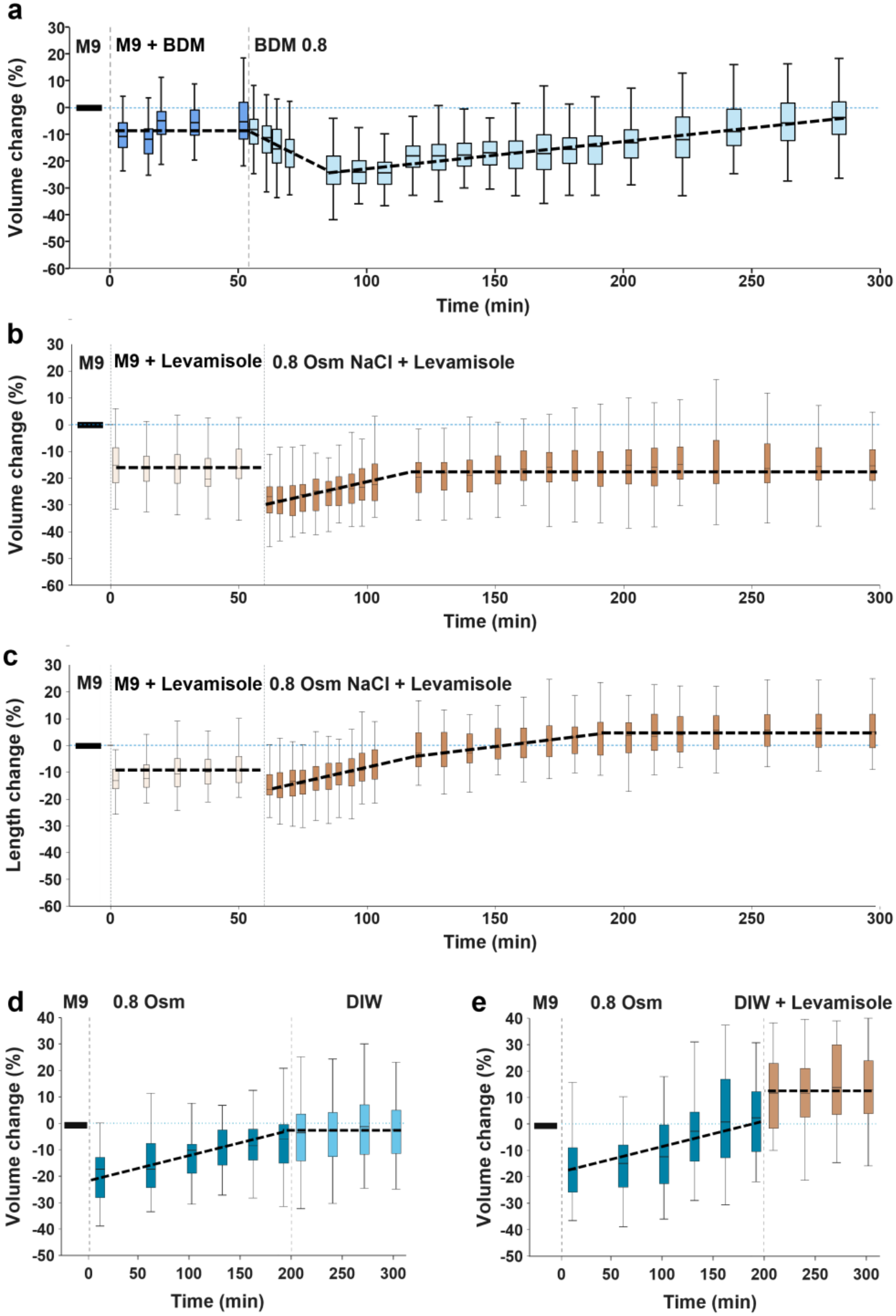
Impaired pharyngeal pumping may alter how rapidly worms shrink after hyperosmotic shock. **(a)** Volume responses to hyperosmotic NaCl exposure following butanedione monoxime (BDM) pretreatment. Volume reached approximately 25% below baseline before gradually recovering toward baseline during continued exposure (*n* = 29). **(b, c)** Volume and length responses to hyperosmotic NaCl in the presence of levamisole (*n* = 26). Volume initially declined by approximately 30% and remained approximately 17% below baseline after partial recovery (b), whereas length initially declined by approximately 18% before recovering to approximately 4% above baseline (c). **(d, e)** Volume responses to deionized water (DIW), alone or with levamisole, following prolonged hyperosmotic exposure. DIW alone produced little additional change, with volume remaining approximately 3% below baseline (d; *n* = 21). DIW combined with levamisole increased volume to approximately 12% above baseline (e; *n* = 33). Hyperosmotic solutions contained 0.8 Osm/L NaCl; BDM and levamisole concentrations were 150 mM and 5 mM, respectively. Percentage changes were calculated relative to individual baselines. Osmolarity values shown in the figure labels (Osm) are in Osm/L. Vertical dashed lines indicate solution changes, and horizontal blue lines mark baseline values. Sample sizes indicate individual worms.

We also examined the response to hyperosmotic shock in the presence of levamisole. Like BDM, levamisole inhibits pharyngeal pumping and can suppress it completely [28, 29]. We hypothesized that hypercontraction of body-wall muscles might keep the mouth open, allowing water and solutes to pass through even when pumping stops. Both length and volume decreased rapidly after hyperosmotic shock (Figure 4b, c). This rapid shrinkage is consistent with the possibility that the mouth remained open, allowing water to leave the body and internal pressure to fall rapidly despite reduced pumping. This observation, along with the BDM findings, supports our hypothesis that pharyngeal pumping plays a central role in how worms respond to changes in external osmolarity.

We next asked how worms would respond to a sudden decrease in external osmolarity after recovering much of the volume lost during hyperosmotic shock. During sustained hyperosmotic exposure, *C. elegans* accumulates glycerol, which raises internal osmolarity and helps restore water balance [2, 5]. Volume remained stable in DIW alone (Figure 4d) but rose above the original M9 baseline in DIW plus levamisole (Figure 4e). Length remained near baseline in DIW alone (Supplementary Figure S3b) and rose above baseline in DIW containing levamisole (Supplementary Figure S3c). In a separate experiment with a longer period of NaCl exposure, both body length and volume rose above baseline after DIW containing levamisole was introduced (Supplementary Figure S3d, e). This means that the large difference between internal and external osmolarity would favor water entry in DIW. The swelling observed with levamisole suggests that the drug may have facilitated this entry, allowing volume and possibly internal pressure to rise.

One of our key findings regarding the response to levamisole was recovery during continued levamisole treatment in Figure 4b, c. Interestingly, length and volume recovered to different extents during continued exposure to levamisole. Length recovered fully, rising slightly above its original M9 baseline, suggesting that the muscles were no longer hypercontracted, while volume recovered only partially and remained below baseline (Figure 4b, c). This incomplete volume recovery suggests that internal pressure may not have returned to its original M9 level possibly because pharyngeal pumping remained suppressed.

### The osmolarity of the surrounding medium influences the response to levamisole

The unexpected difference in the recovery of length and volume (Figure 4b, c) raised a question about the role of pharyngeal activity. We therefore asked whether it might influence how *C. elegans* responds to levamisole under different osmotic conditions. To examine how the response to levamisole developed over time under different osmotic conditions, length was monitored in M9 and DIW at the same drug concentration. In M9, worms shortened rapidly and then began to lose hypercontraction as they recovered to baseline (Figure 5b). This pattern is consistent with the findings of Florin et al. [24], who reported that wild-type worms began to relax after 15 min on 1 mM levamisole. However, in DIW, length remained near baseline for approximately 1 h before declining over the second hour (Figure 5a). No shortening was apparent during the first hour. This was surprising because previous studies have shown that wild-type *C. elegans* pump more frequently in dilute buffer than in standard buffer [9]. The excretory system helps regulate fluid balance under hypotonic conditions [30, 31]. One possible explanation is that drug uptake is lower when worms pump at a higher rate and that the excretory system is more effective at flushing unwanted chemicals from the body under these conditions. When we followed a separate cohort for longer, we found that the delayed shortening in DIW was temporary. The worms gradually regained length and approached their original baseline, which matched the timeline of losing hypercontraction (Figure 5c).

**Figure 5.**
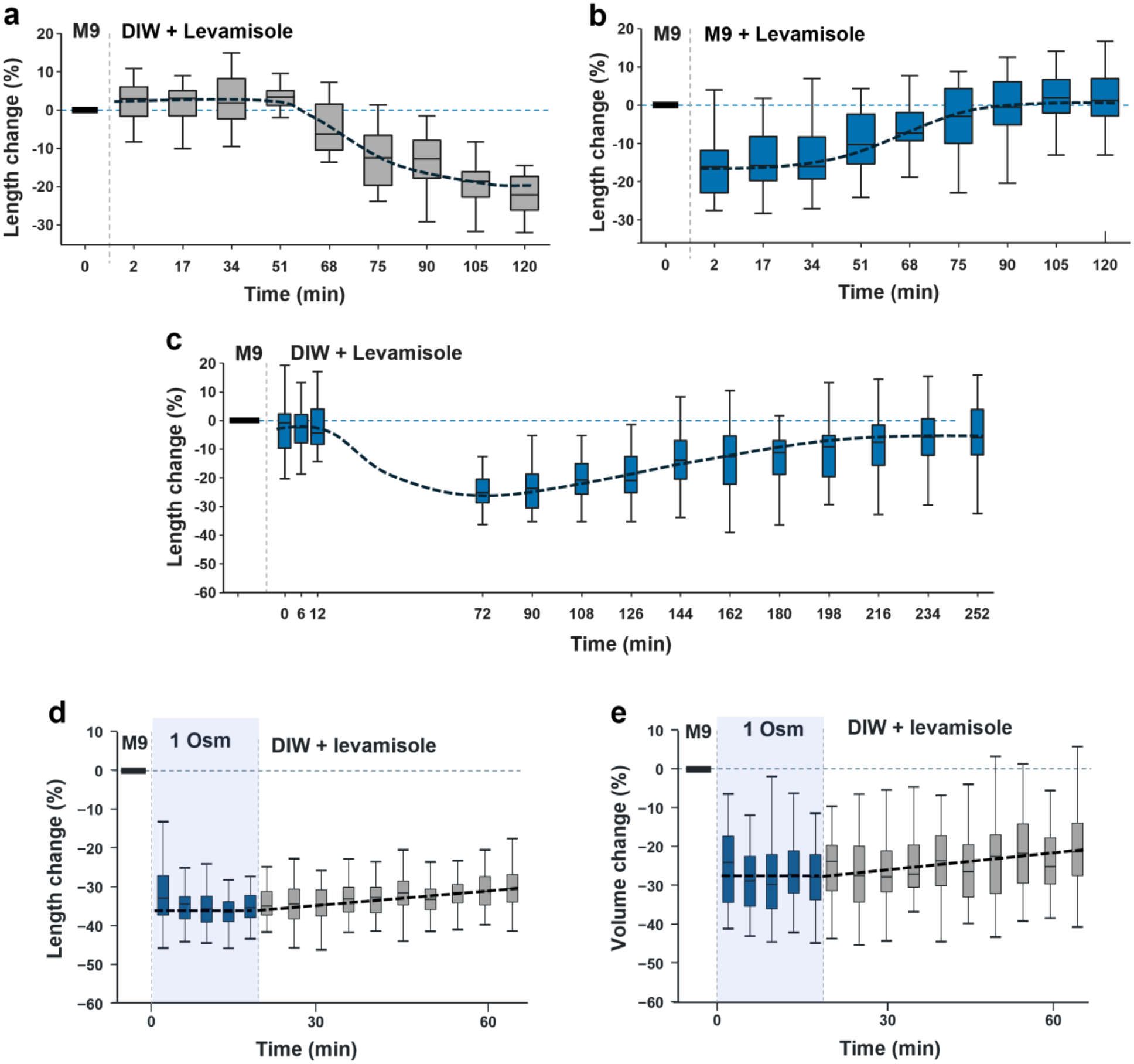
Temporal patterns of levamisole-associated muscle hypercontraction and subsequent relaxation. **(a, b)** Body length during 120 min of levamisole exposure. In deionized water (DIW), body length remained near baseline for approximately 1 h before declining (a, *n* = 28). In M9, body length decreased rapidly and then recovered toward baseline (b, *n* = 35). **(c)** During longer exposure to levamisole in DIW, delayed shortening was followed by gradual recovery toward baseline (*n* = 19). **(d, e)** Body length (d, *n* = 22) and volume (e, *n* = 17) decreased during exposure to 1 Osm/L NaCl and remained below baseline after the medium was replaced with DIW containing levamisole. Levamisole was used at 5 mM. Changes are shown relative to each worm’s M9 baseline. Blue shading indicates hyperosmotic exposure. Osmolarity values shown in the figure labels (Osm) are in Osm/L. Vertical dashed lines indicate solution changes, and horizontal blue lines mark baseline values. Sample sizes indicate individual worms.

We also asked whether mouth closure and the absence of pharyngeal pumping immediately after hyperosmotic shock could limit the oral uptake of levamisole. We previously observed that body volume increased when they were placed in DIW containing levamisole after recovering from hyperosmotic shock (Figure 4e). Here, we changed the medium to DIW containing levamisole while the worms were still shrunken following brief exposure to a high-osmolarity solution. If drug uptake occurred, we expected the mouth to be forced open, allowing DIW to enter the body and rapidly restore internal pressure. However, we observed almost no effect of the drug (Figure 5d, e; Supplementary Figure S4a, b), consistent with limited drug uptake or altered muscle responsiveness. Glycerol production may have contributed to the gradual recovery in volume [2, 5].

## Discussion

Within 1–3 min of raising external osmolarity from approximately 0.35 to 0.8 Osm/L, *Caenorhabditis elegans* showed comparable reductions in body length and volume in NaCl, sorbitol, and glycerol. Replacing M9 with NaCl at the same nominal osmolarity produced no detectable change in either measure (Figure 2a–d). These comparisons identify the increase in external osmolarity as the principal driver of acute shrinkage across the three solutes tested. The accompanying volume loss is consistent with water leaving the animal and reducing the hydrostatic pressure that holds the cuticle under tension [1, 2]. During sustained NaCl exposure, worms gradually regained length and volume over the following hours (Figure 2e, f). The kinases WNK-1 and GCK-3 contribute to early volume recovery, with GCK-3 acting in the hypodermis and intestine [3]. Over longer exposures, glycerol synthesis involving *gpdh-1* and *gpdh-2* promotes water retention by reducing the osmotic gradient that initially drove water out of the animal [2, 5].

As we increased NaCl osmolarity stepwise, body length and volume decreased approximately linearly before approaching a plateau near 0.8 Osm/L (Figure 3a, b). This pattern is consistent with a progressive decline in internal pressure as water leaves the animal and tension on the cuticle falls [1]. Given how rapidly the worms shrank, we expected a prompt rebound when baseline osmolarity was restored. Instead, animals that were still shrunken at the time of the exchange regained length and volume gradually (Figure 3c, d). Worms transferred directly from M9 to deionized water (DIW), however, swelled promptly (Figure 3e). These responses raised the question of what limits water entry when external osmolarity falls.

We hypothesized that water entry depends on both pharyngeal pumping and whether the mouth remains open when pumping slows. After several hours in food-free M9, a condition known to reduce pumping [8], worms continued to lose volume after transfer to DIW. When the same transfer included levamisole, which can suppress pharyngeal pumping [28, 29], the worms instead swelled toward their original baseline (Figure 3f, g).

To examine whether muscle contraction also influences water loss, we compared shrinkage during hyperosmotic shock in the presence of levamisole and the muscle relaxant 2,3-butanedione monoxime (BDM). With BDM, volume declined gradually and reached its minimum approximately 30 min after the onset of shock. With levamisole, shrinkage remained rapid (Figure 4a–c). One possible explanation is that muscle relaxation under BDM restricted fluid passage through the pharynx, whereas levamisole-induced body-wall hypercontraction helped keep the mouth open despite reduced pumping. During continued exposure to 0.8 Osm/L NaCl and levamisole, body length recovered to slightly above its M9 baseline, while volume remained approximately 17% below baseline (Figure 4b, c). Measuring length alone would therefore have obscured the persistent volume deficit.

We next used levamisole-induced shortening to ask whether the surrounding medium influenced the onset of the drug response. At the same levamisole concentration, worms shortened rapidly in M9. In DIW, their length remained near baseline for approximately 1 h before declining and later recovering (Figure 5a–c). Wild-type worms pump more frequently in dilute solutions than in standard M9 [9]. Faster fluid turnover in the pharynx could therefore shorten the time available for absorption before the fluid is expelled. The response also depended on the stage of osmotic recovery. DIW containing levamisole produced little swelling when given while worms were still shrunken after a brief hyperosmotic shock (Figure 5d, e), but increased volume above the original M9 baseline when given after prolonged recovery (Figure 4e). These observations raise the possibility that mouth opening and pharyngeal pumping influence the timing of oral drug uptake. Direct measurements of mouth opening and internal drug concentration would help distinguish changes in uptake from changes in muscle responsiveness.

Our six-well platform enabled us to follow these transitions in individual animals with minimal handling (Figure 1). A single solution exchange exposes up to 79 individually housed worms in each treatment well, while the six wells can receive different treatment sequences independently. Each worm remains in its mapped miniwell, allowing us to relate changes in body length and volume to its own baseline and to the timing of each solution exchange. Imaging freely moving animals also avoids immobilization, which could alter the physiological responses under study. Automated segmentation made it practical to measure both length and projected area across the thousands of images acquired in each experiment. YOLO inference averaged 5.53 ms per image on an NVIDIA RTX 3060. The full workflow took about 0.87 s per image, including mask cleanup, measurements, and creating and saving the Excel workbook. Manually outlining a single worm could take approximately 20–60 s. For an experiment with 10,000 single-worm images, these rates would correspond to about 2.4 h of automated processing and 56–167 h of manual outlining, an estimated saving of 53–164 h per experiment.

## Materials and methods

### Chemicals and reagents

Osmotic treatments included sodium chloride (NaCl, Sigma-Aldrich, cat. no. S7653), molecular biology–grade glycerol (Fisher BioReagents, cat. no. BP229-1), and D-sorbitol (Fisher BioReagents, cat. no. BP439-500). M9 buffer served as the baseline medium, and deionized water (DIW) was used for dilution and hypoosmotic exposure. We also used 2,3-butanedione monoxime (BDM, Thermo Scientific, cat. no. A14339.22) at a final concentration of 150 mM and levamisole hydrochloride (TCI America, cat. no. T1215) at a final concentration of 5 mM.

### *C. elegans* culture and preparation

Wild-type *Caenorhabditis elegans* N2 were obtained from the Caenorhabditis Genetics Center (University of Minnesota, Minneapolis, MN, USA). Animals were maintained at 20 °C on nematode growth medium agar plates seeded with *Escherichia coli* OP50. Age-synchronized cohorts were generated by alkaline hypochlorite treatment of gravid hermaphrodites. The bleaching solution contained 8.0 mL water, 0.5 mL 5 N KOH, and 1.5 mL sodium hypochlorite stock solution. Recovered embryos were washed repeatedly with M9 buffer and cultured to the first day of adulthood. Day-1 adults were transferred directly from culture plates to M9 buffer and loaded individually into separate miniwells. Animals were maintained in M9 for 1 h before treatment.

### Device fabrication and fluidic integration

The miniwell master mold was designed using Carbide Create Pro (Carbide 3D) and CNC-milled from poly(methyl methacrylate) (PMMA) using a Nomad 883 Pro milling machine (Carbide 3D). Machining toolpaths were generated from the design, and sequential roughing and finishing passes defined the mold features. Polydimethylsiloxane (PDMS; SYLGARD 184, Dow) was prepared by mixing the base and curing agent at a 10:1 mass ratio. The mixture was cast onto the mold, degassed under vacuum for approximately 60 min, and cured at 65 °C for approximately 4 h. The demolded structure contained 79 circular miniwells, each 1.2 mm in diameter and 6.5 mm in depth (Figure 1a).

The PDMS arrays were bonded to flat PMMA substrates using a double-sided silicone pressure-sensitive adhesive film (ARseal 90880, Adhesives Research; nominal thickness, 142 µm). The film sealed the lower openings to form the miniwell floors, while the PMMA substrates provided structural support. Before assembly, the substrates were cleaned with isopropanol and allowed to dry. The adhesive film was laminated onto the substrates and held under a uniformly distributed compressive load for 2 min. The exposed adhesive surface and the mating PDMS surface were then treated with oxygen plasma using a PDC-001 plasma cleaner (Harrick Plasma) for 60 s at a chamber pressure of 700 mTorr, monitored using a PDC-VCG vacuum gauge. Following treatment, the surfaces were aligned and brought into conformal contact under gentle pressure for 10–15 s at room temperature. One completed array was positioned within each well of a standard six-well plate, providing 474 positions for individually housed animals (Figure 1a).

The standard plate lid was machined to accommodate fluid-delivery and suction connections above each treatment well (Figure 1b). Two PMMA layers were also machined and assembled on top of the modified lid. One layer contained channels connecting the fluidic pathways, while the other provided mounting features for the valves (Figure 1a). Solution routing was controlled using normally closed, 2/2-way Microvalve Classic valves (MVL-22-NC-08 series; memetis GmbH, Karlsruhe, Germany). Treatment solutions were stored in Fisherbrand bottles serving as pressurized reservoirs. Solution delivery was driven by pressurized reservoirs regulated using a pressure controller (OB1 MK4, Elveflow). Flow was monitored using an in-line flow sensor (MFS, Elveflow) with a working range of 0.2–5 mL/min.

### Dataset preparation and annotation

The dataset comprised 1,000 brightfield images of adult wild-type N2 *C. elegans*, obtained through manual image acquisition and extraction of video frames. Frames were selected following visible changes in animal position or posture to reduce near-duplicate images while retaining variation in body curvature and orientation. The dataset included variation in illumination, focus, motion blur, and background complexity, as well as images containing eggs or debris and background-only images. We manually segmented adult worm bodies using the Computer Vision Annotation Tool (CVAT) to generate ground-truth masks, annotating each animal as a separate instance. Images were partitioned into training, validation, and test sets comprising 700 (70%), 200 (20%), and 100 (10%) images, respectively. The training set was used to fit the model, the validation set to monitor performance during training, and the test set to evaluate the trained model.

### Deep learning model training and evaluation

Worm instance segmentation was performed using the Ultralytics You Only Look Once (YOLO) framework, specifically the YOLO26n-seg model. Training augmentations included random rotation within ±30°, translation within ±15% of the image dimensions, scaling within ±5%, and horizontal and vertical flipping with probabilities of 0.5 and 0.1, respectively. Gaussian blur, contrast-limited adaptive histogram equalization (CLAHE), and random gamma adjustment were applied with probabilities of 0.5, 0.5, and 0.3, respectively.

The model was trained for a maximum of 250 epochs using stochastic gradient descent, a batch size of eight, an input resolution of 384 × 384 pixels, and a weight decay of 5 × 10^−4^. Early stopping was configured with a patience of 50 epochs. Training was performed using Python 3.14.3 on Windows 11 with CUDA 12.1 acceleration, on a workstation equipped with an Intel Xeon w5-2445 processor, 32 GB RAM, and an NVIDIA RTX 5000 Ada GPU with 32 GB VRAM.

Instance-segmentation performance was evaluated on the 100-image test set by comparing predicted worm masks with manually annotated ground-truth masks. The model achieved a mask mean average precision of 0.992 at an intersection-over-union (IoU) threshold of 0.5 (mAP@0.5), with a peak instance-level F1 score of approximately 0.98 at a prediction confidence threshold of 0.597.

### Quantification of body dimensions

Projected body area and body length were calculated from the processed segmentation masks. Pixel measurements were converted to physical units using the spatial calibration of the imaging system. Projected area, *A*, was obtained by multiplying the number of foreground pixels by the squared calibration factor. Body length, *L*, was determined from the longest path along the skeletonized mask and converted to µm using the same calibration.

Assuming approximate radial symmetry, body volume was estimated from projected area and length using the cylindrical approximation described by Gilpin et al. [13]:

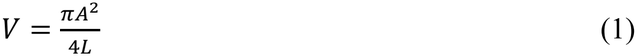

Here, *V* denotes estimated body volume, *A* denotes projected body area, and *L* denotes body length. Length, area, and volume were expressed in µm, µm^2^, and µm^3^, respectively. This calculation provides a geometric estimate of body volume from two-dimensional images.

Before treatment, animals were maintained in M9 for 1 h. Measurements collected during this period were averaged to establish baseline body length (*L*_*i*,0_) and estimated volume (*V*_*i*,0_) for each animal *i*. At each time point *t* after exposure, individual percentage changes were calculated relative to the corresponding baseline:

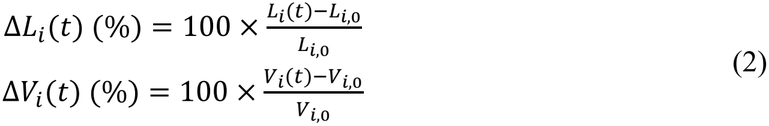

Here, *L*_*i*_(*t*) and *V*_*i*_(*t*) represent the body length and estimated volume of animal *i* at time point *t* after exposure. Volume percentage changes were calculated directly from the estimated volumes obtained using Eq. (1). Individual percentage changes in each parameter were then averaged across animals at each time point.

## Conclusion

Hyperosmotic stress causes *Caenorhabditis elegans* to rapidly lose water and shrink within minutes, followed by gradual recovery over hours and acclimation over days. As external osmolarity increased stepwise, body length and volume decreased progressively and approximately linearly before approaching a plateau, consistent with a progressive loss of internal pressure. The response to a subsequent change in osmolarity depended not only on the new environment but also on the animal’s prior treatment and physiological state. These observations suggest that mouth closure following hyperosmotic shock limits water uptake, while pharyngeal pumping helps maintain internal hydrostatic pressure and regulates the uptake of water and dissolved compounds. Reduced pharyngeal pumping may restrict drug uptake, whereas elevated pumping activity may delay drug-induced responses. Because body length and volume do not always recover at the same rate, measuring both provides a clearer view of whether a change reflects muscle hypercontraction, water loss, or restoration of internal pressure. These findings provide a basis for investigating how osmotic history shapes later physiological responses.

## Supporting information

Supplementary material_Dynamics of Osmotic Response_Safaeian et al.

## Author contributions

Conceptualization, methodology, formal analysis, data curation, and figure preparation, P.S., Z.H., and M.A.; writing—original draft preparation, P.S.; writing—review and editing, P.S. and S.S.; visualization, P.S.; supervision, project administration, and funding acquisition, S.S. All authors have read and approved the final version of the manuscript.

## Institutional review board statement

Ethical review and approval were not required for this study because it involved only the invertebrate nematode *Caenorhabditis elegans*. No human participants or vertebrate animals were involved.

## Informed consent statement

Not applicable.

## Data availability statement

The datasets generated and analyzed during this study are available from the corresponding author upon reasonable request. The datasets are not currently publicly available because they are part of ongoing research.

## Acknowledgments

The authors thank the Caenorhabditis Genetics Center (CGC), which is funded by the NIH Office of Research Infrastructure Programs (P40 OD010440), for providing *C. elegans* strains. ChatGPT (OpenAI) was used to assist with manuscript drafting and language editing. All AI-assisted content was reviewed and revised by the authors, who take full responsibility for the accuracy and integrity of the manuscript.

