## Supplementary material_Dynamics of Osmotic Response_Safaeian et al. for "Dynamics of Osmotic Response in *Caenorhabditis elegans* Using an Integrated Automated Fluidic and Imaging Platform"

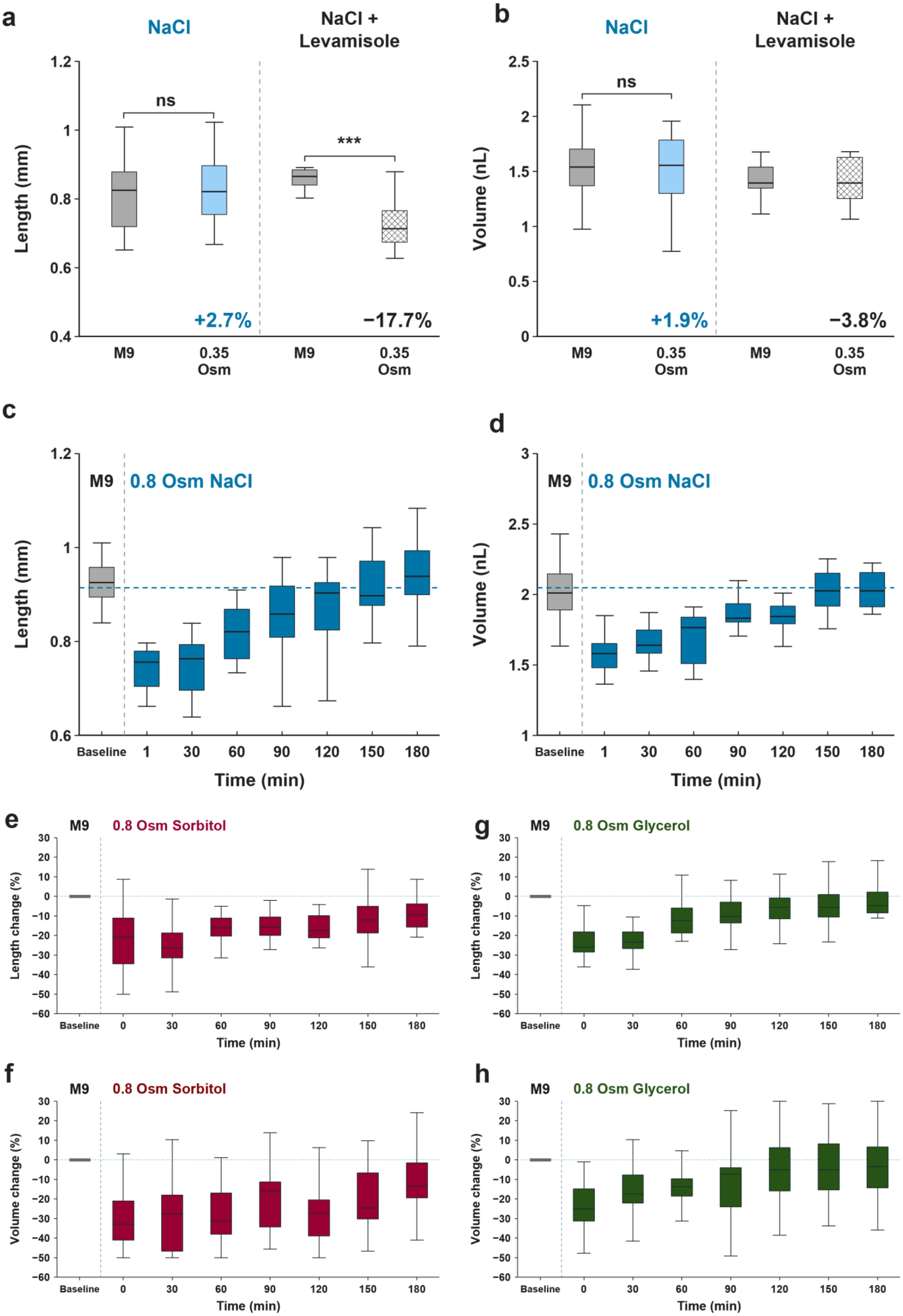

### Supplementary material

**Figure S1. Rapid shrinkage across different osmolytes and gradual recovery during sustained exposure.** **(a, b)** Body length (a, mm) and volume (b, nL) measured in M9 and after M9 was replaced with 0.35 Osm/L NaCl alone ($n = 34$) or 0.35 Osm/L NaCl containing 5 mM levamisole ($n = 22$). In the levamisole condition, body length decreased by 17.7% and volume decreased by 3.8% relative to the M9 baseline. **(c, d)** Body length (c, mm) and volume (d, nL) measured before and during 180 min of continuous exposure to 0.8 Osm/L NaCl ($n = 17$). **(e, f)** Percentage changes from each animal’s M9 baseline in body length (e) and volume (f) during 180 min of exposure to 0.8 Osm/L sorbitol ($n = 32$). **(g, h)** Corresponding percentage changes in body length (g) and volume (h) during 180 min of exposure to 0.8 Osm/L glycerol ($n = 23$). Statistical comparisons in panels a and b were performed using two-sided exact Wilcoxon signed-rank tests on matched animals. Holm correction was applied across the four comparisons. Symbols indicate adjusted $P$ values (***, $P \leq 0.001$; ns, $P > 0.05$). Osmolarity values shown in the figure labels (Osm) are in Osm/L. Vertical dashed lines indicate solution changes, and horizontal blue lines mark baseline values. Sample sizes indicate individual worms.

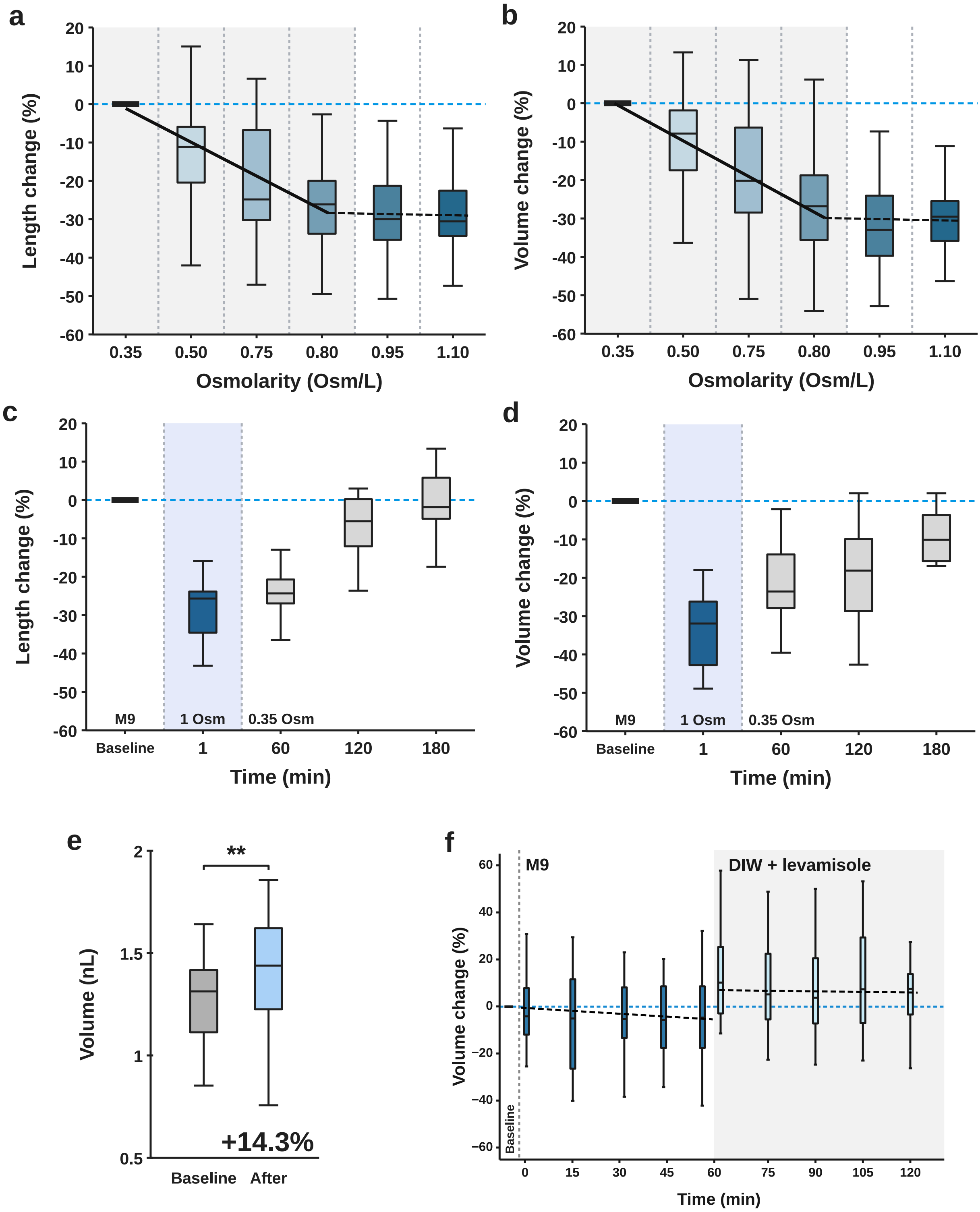


**Figure S2. Linear shrinkage during progressive hyperosmotic shock and dependence of the hypoosmotic response on prior exposure.** **(a, b)** Percentage changes from each animal’s M9 baseline in body length (a) and volume (b) as NaCl osmolarity increased stepwise from 0.35 to 1.10 Osm/L ($n = 41$). Both measures decreased most steeply between 0.35 and 0.80 Osm/L. **(c, d)** Body length (c) and volume (d), expressed relative to the M9 baseline, after exposure to 1.0 Osm/L NaCl followed by replacement with 0.35 Osm/L NaCl; recovery was monitored for 180 min ($n = 37$). **(e)** Volume at the M9 baseline and after direct exposure to deionized water (DIW); volume increased by 14.3% ($n = 26$). **(f)** Percentage change in volume during M9 incubation and for 60 min after DIW containing 5 mM levamisole was introduced at 60 min ($n = 24$). In panel e, ** indicates adjusted $P \leq 0.01$. Osmolarity values shown in the figure labels (Osm) are in Osm/L. Vertical dashed lines indicate solution changes, and horizontal blue lines mark baseline values. Sample sizes indicate individual worms.

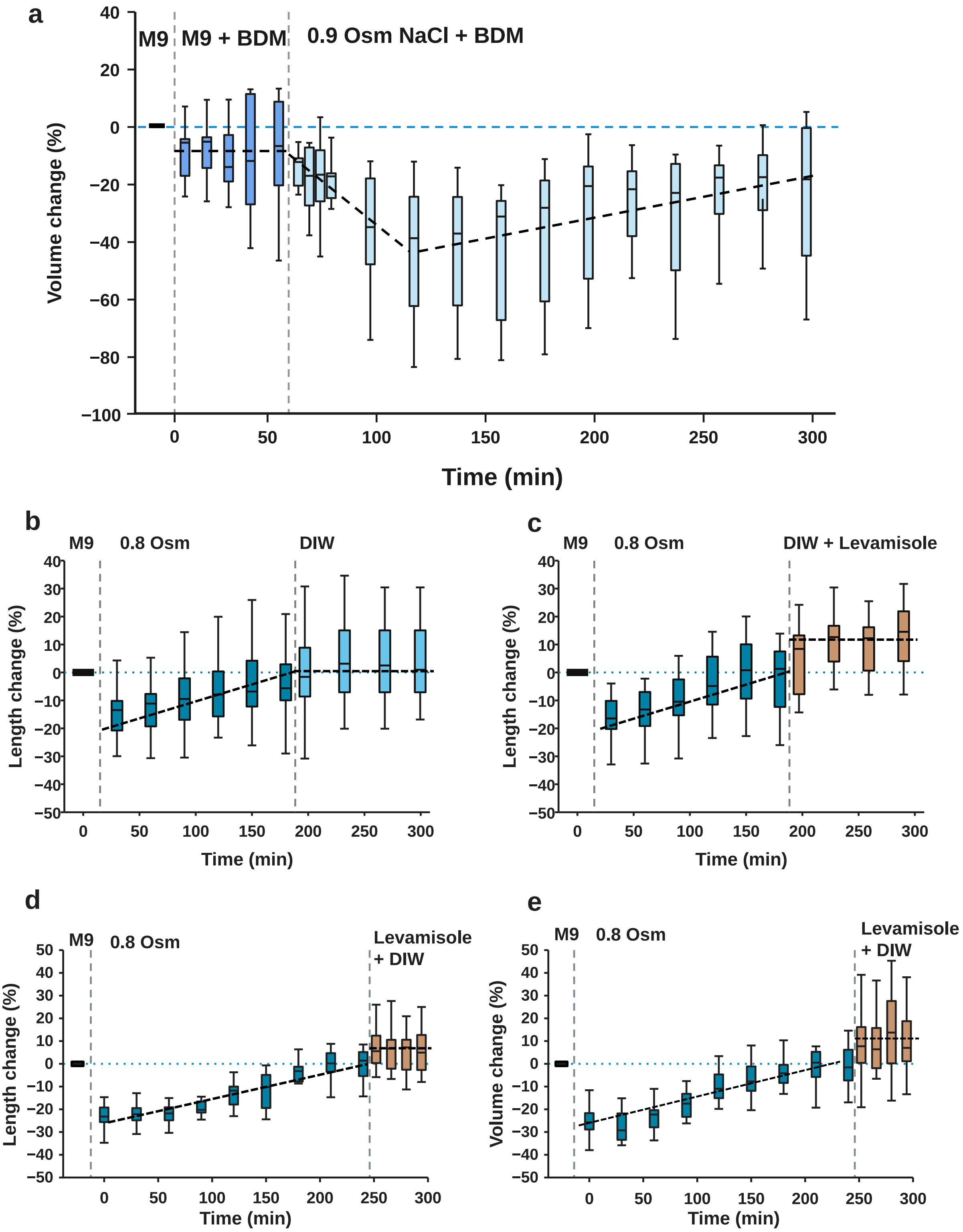


**Figure S3. Impaired pharyngeal pumping may alter how rapidly worms shrink after hyperosmotic shock. (a)** Percentage change in volume after addition of 2,3-butanedione monoxime (BDM) to M9 and subsequent exposure to 0.9 Osm/L NaCl with BDM ($n = 18$). Volume declined during NaCl exposure and partially recovered by 300 min. **(b, c)** Percentage change in body length during exposure to 0.8 Osm/L NaCl and after transfer at approximately 180 min to deionized water (DIW) alone (b, $n = 14$) or DIW containing levamisole (c, $n = 12$). **(d, e)** Percentage changes in length (d) and volume (e) when the transfer from 0.8 Osm/L NaCl to DIW containing levamisole occurred at approximately 240 min ($n = 20$ for each panel). All changes are relative to the M9 baseline. Osmolarity values shown in the figure labels (Osm) are in Osm/L. Vertical dashed lines indicate solution changes, and horizontal blue lines mark baseline values. Sample sizes indicate individual worms.

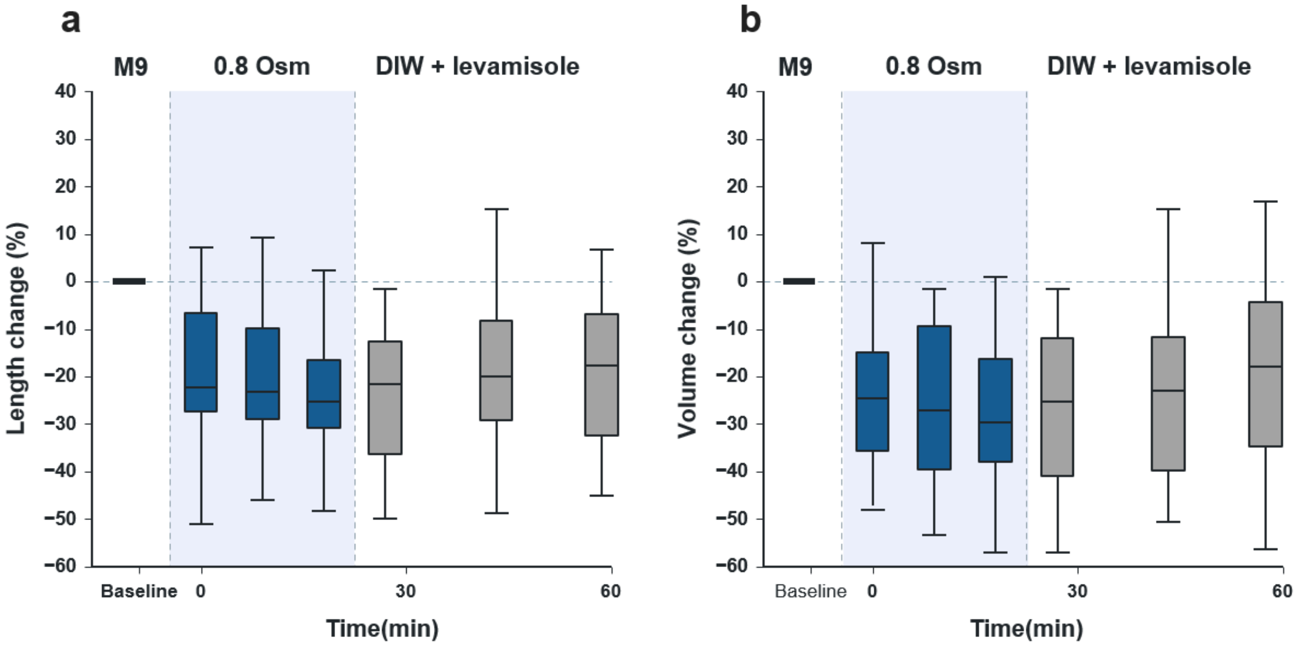


**Figure S4. Body length and volume after deionized water with levamisole early in hyperosmotic exposure. (a, b)** Percentage changes in body length (a) and volume (b) during exposure to 0.8 Osm/L NaCl (shaded interval) and after transfer to deionized water (DIW) containing levamisole ($n = 16$). Median length and volume remained below baseline through 60 min. Osmolarity values shown in the figure labels (Osm) are in Osm/L. Vertical dashed lines indicate solution changes, and horizontal blue lines mark baseline values. Sample sizes indicate individual worms.
